# Extracellular Matrix Micropatterning for Regulation of Endothelial Cell-Cell Junction Position

**DOI:** 10.64898/2026.11.28.769883

**Authors:** Sapir Solomon, Noa Ben-Asher, Leeya Engel

## Abstract

**Purpose:** The position and stability of cell–cell junctions are thought to depend on the spatial organization of cell-matrix adhesions, but how extracellular matrix (ECM) geometry controls junctions in endothelial cell (EC) pairs remains unclear. We aimed to develop a micropatterning platform that confines pairs of ECs and controls the position of their intercellular junction.

**Methods:** We fabricated gelatin micropatterns on glass by maskless photopatterning. We seeded human umbilical vein endothelial cells (HUVECs) on 50 µm square and bowtie patterns. We characterized junction position and length, as well as the localization of vascular endothelial-cadherin (VE-cad), F-actin and paxillin, using immunofluorescence. We examined junction dynamics by live-cell imaging and tracked the orientation of the nucleus–nucleus axis over time.

**Results:** On both geometries, HUVEC pairs spread over the entire pattern. On bowtie patterns, the junction was consistently located at the narrow central region and was shorter than on square patterns (26.9 ± 8.7 vs. 58.8 ± 11.1 µm; p < 0.001). Paxillin was concentrated at the cell periphery, away from the junction. Live-cell imaging revealed rotation in 28 of 59 pairs on square patterns (47%) but in none of 51 pairs on bowtie patterns (p < 0.0001), and the mean change in axis orientation was higher on square patterns (18.8° vs. 8.4° per 30 min; p < 0.0001).

**Conclusions:** Bowtie micropatterns stabilize the junction position of EC pairs, whereas square patterns permit rotation, providing a controlled platform for studying how cell-matrix adhesion geometry influences endothelial adherens junction organization.

## 1 Introduction

Endothelial cells (ECs) line the inner surface of all blood and lymphatic vessels and form a selective barrier between the blood and the surrounding tissues [1]. The integrity of this barrier depends largely on adherens junctions (AJs), in which vascular endothelial-cadherin (VE-cad), a cadherin expressed exclusively in ECs, mediates homophilic adhesion between neighboring cells and is anchored to the actin cytoskeleton through cytoplasmic partner proteins [2]. Endothelial cell-cell junctions are highly dynamic: they open and reseal during physiological processes such as immune surveillance and acute inflammation, whereas loss of junctional control contributes to pathological conditions such as edema and chronic inflammatory disease [3,4]. Identifying the factors that govern the organization and stability of endothelial junctions is therefore of fundamental importance.

Cell-cell junctions do not function independently of cell-matrix adhesion. ECs adhere to the extracellular matrix (ECM) mainly through integrins, which link the ECM to the actin cytoskeleton and transmit mechanical and biochemical signals that regulate cell shape, migration and survival [5,6,7]. Because both adhesion systems are coupled to the same contractile cytoskeleton, the spatial organization of the ECM can influence the forces acting on cell-cell junctions. Tseng et al. demonstrated this in epithelial cell doublets confined on ECM micropatterns of different geometries: junctions whose extremities contacted the ECM were continuously displaced and subjected to high tension, whereas junctions positioned above ECM-free regions remained stable [8]. They additionally observed that on hollow square patterns, where the ECM lined the entire periphery of the doublet, the cells rotated persistently around each other [8]. Micropatterning has also been used to study AJ mechanics in ECs; using bowtie-shaped ECM patterns on microneedle force sensors, Liu et al. showed that the size of endothelial AJs is regulated by the tugging force transmitted across the cell–cell contact [9]. In addition, capillary ECs confined on square micropatterns were shown to rotate spontaneously [10]. However, to our knowledge, how ECM geometry determines both the position of the junction and its stability over time in EC pairs has not been systematically examined.

Addressing this question requires the ability to design ECM micropatterns and iteratively adapt their geometry to the cell type of interest. Conventional micropatterning approaches, such as microcontact printing, rely on stamps or photomasks produced by photolithography, which requires clean-room facilities and slows the design–test cycle [11]. Maskless photopatterning overcomes this limitation by projecting a digitally defined ultraviolet (UV) pattern onto an antifouling layer, so that a new geometry can be tested simply by changing a digital file [12,13]. As the ECM protein, gelatin is well suited for this purpose: denaturation of collagen exposes arginine-glycine-aspartic acid (RGD) sequences recognized by integrins, supporting EC adhesion and spreading, and unlike native collagen, gelatin does not self-assemble into fibrils and therefore adsorbs as a uniform layer [14,15].

Here, we used maskless photopatterning to develop square and bowtie gelatin micropatterns that reproducibly confine pairs of human umbilical vein endothelial cells (HUVECs), a widely used model of human endothelium [16], and control the position of their intercellular junction. Using immunofluorescence, we characterized junction position and length and the spatial relationship between cell-cell and cell-matrix adhesions. In addition, using live-cell imaging, we observed the stability of the junction position over time. We show that bowtie patterns stabilize the junction at the narrow central region, whereas on square patterns the cell pairs rotate, establishing a controlled platform for investigating how the geometry of cell-matrix adhesion shapes endothelial AJs.

## 2 Materials and methods

### 2.1 ECM micropatterning on glass-bottom dishes

The full micropatterning process described in Section 2.1 is summarized in Fig. 1.

**Fig. 1.**
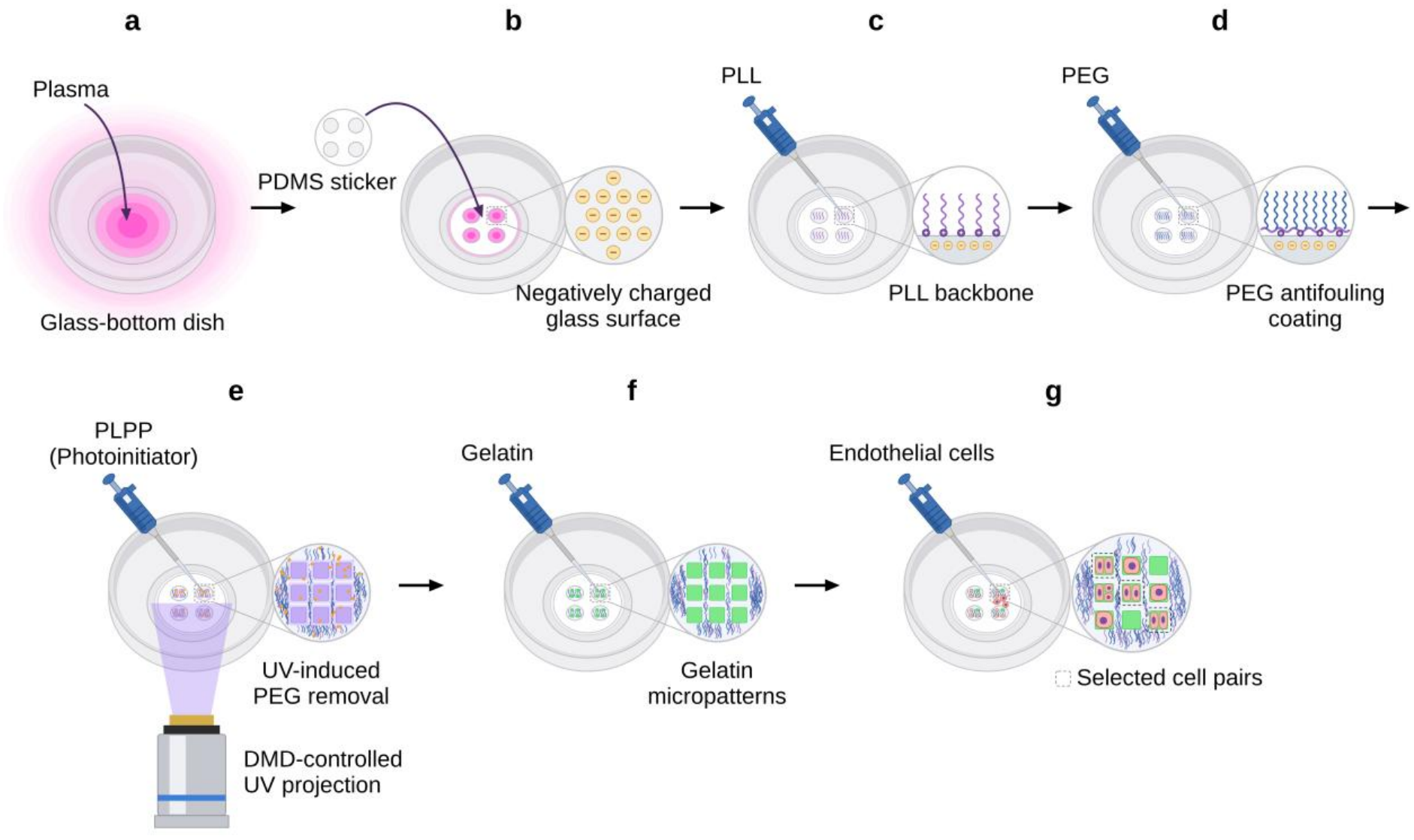
Process flow for maskless photopatterning to generate gelatin micropatterns. (a) Expose glass surface to atmospheric plasma. (b) Attach PDMS sticker to create wells. (c) Add PLL to form an adhesion layer. (d) Passivate surface with anti-fouling PEG. (e) Add UV-sensitive photo initiator (PLPP) to the surface; then use Alveole PRIMO system to project the digital maskless micropattern with UV light on glass, resulting in the local photodegradation of the anti-fouling PEG-brush. (f) Incubate with ECM protein, which selectively adsorbs onto the deprotected areas, resulting in the obtained patterns. (g) Seed cells and incubate to achieve the desired shape.

#### 2.1.1 Passivation

We created gelatin micropatterns on glass-bottom dishes (CELLview 35 × 10 mm, Greiner Bio-One #627860). The plates were exposed to atmospheric plasma (PE-50, Plasma Etch Inc., Carson City, NV, USA) at 30W for 60 s to clean and negatively charge the glass surface. Right after the plasma treatment, circular silicone stickers (0.254 mm thick), each containing four 3.8-mm-diameter wells, were applied to the glass surface to create wells. Each well was filled with 20 µl of 0.01% poly-L-lysine (PLL; Sigma-Aldrich #P4707) and incubated overnight at 4°C. The following day, the wells were rinsed twice with phosphate-buffered saline (PBS) solution (Sigma-Aldrich #D8537) followed by rinsing twice with deionized water (DIW).

Following the rinse, methoxy polyethylene glycol succinimidyl valerate (mPEG-SVA; LAYSAN BIO INC #NC0107576) solution was prepared. The powder is stored in -20°C, therefore it was thawed for 10 min in room temperature (RT) before use to prevent moisture condensation. The powder was then dissolved in a 0.1M HEPES buffer solution (pH 8.5) (Sigma-Aldrich #H3537) to a final concentration of 100mg/ml. A volume of 20 µl of the resulting PEG solution was applied to each well, after ensuring excess DIW from the washing step was removed. The samples were incubated for 1 h to allow for the covalent PEG-PLL attachment. Subsequently, the samples were washed again as described for PLL to remove excess PEG that was not attached to the surface.

#### 2.1.2 Maskless photopatterning

We dried the wells were with N2 gas before applying in each well 4 µl of PLPP photoinitiator (Alvéole), diluted 1:6 in 97% ethanol. We incubated the plates were at RT for at least 30 min to let the PLPP dry prior photopatterning. When the PLPP is exposed to UV light it becomes acidic and degrades the PEG it is in direct contact with [17]. We then exposed the PEG-coated surfaces to digitally defined UV patterns using the PRIMO maskless photopatterning system (Alvéole) at a dose of 30 mJ/mm^2^, resulting in local photodegradation of the PEG layer according to the digital files created in ImageJ 1.54p software (Fig. 2). The Patterns were spaced 150 µm apart (edge to edge). Following UV exposure, we rinsed the plates three times with DIW to remove residual PLPP and photodegraded PEG, and stored them in PBS at 4°C until the next step. Micropatterned samples can be stored in PBS for at least several days [18].

**Fig. 2.**
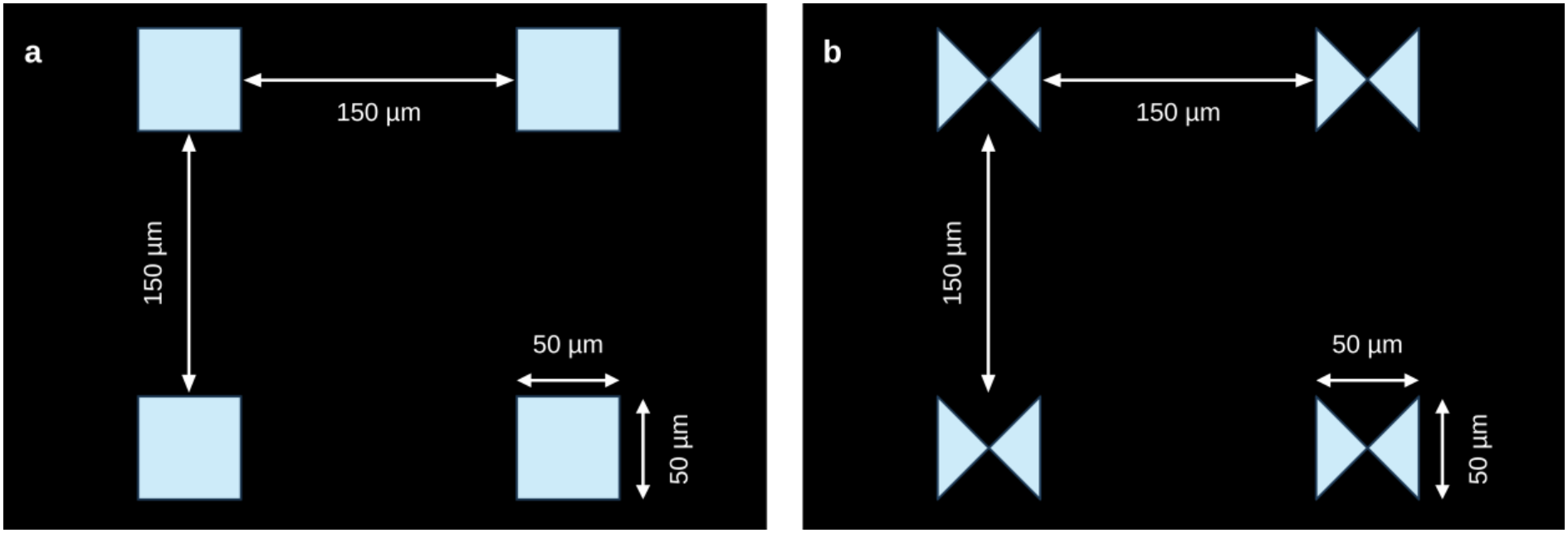
Digital files created in ImageJ for maskless lithography. (a) Square and (b) bowtie micropatterns (50 × 50 µm) arranged in array with 150 µm edge-to-edge spacing. Dimensions of canvas: 1824×1140 pixels, µm/px ratio: 0.24. Schematic, not to scale.

For ECM we used 0.1mg/ml solution of porcine gelatin fluorescently tagged with Oregon Green 488 (Thermo-Fisher Scientific #G13186) in PBS. We incubated the plates for 1 h in RT, followed by washing three times with PBS to remove the excess gelatin that did not attach to the patterns. For the paxillin staining experiment, non-fluorescent bovine gelatin (Sigma-Aldrich #G1393), diluted 1:10 in PBS was used instead of fluorescently labeled gelatin.

#### 2.1.3 Cell culture

We cultured HUVECs (ScienCell Research Laboratories #8000) from passages 5-10 in Endothelial Cell Medium (ScienCell Research Laboratories #1001) supplemented with fetal bovine serum (FBS; ScienCell Research Laboratories #0025), growth factors (ScienCell Research Laboratories #1052) and penicillin/streptomycin solution (ScienCell Research Laboratories #0503).

Prior to cell seeding, we added 20 µl of culture medium to each well and incubated the plates at 37°C and 5% CO_2_ while resuspending cells. We then added cell suspension containing 1000 cells to each well, to obtain approximately two cells per pattern. Following seeding, we incubated the plates at 37°C and 5% CO_2_ for 1 h to allow the cells to adopt the shape of the patterns. Subsequently, we added 2 ml of pre-warmed culture medium to each dish to wash non-adherent cells. We then incubated the cells at 37°C and 5% CO_2_ for overnight until the next step, either fixation or live cell imaging.

### 2.2 Immunofluorescence

After incubation of overnight in incubator, we fixed the cells with 4% paraformaldehyde (PFA) in PBS, prepared from a 16% PFA stock solution (Thermo Fisher Scientific #043368.9L). After aspirating off the culture medium, we rinsed the samples three times with PBS and incubated with 4% PFA for 15 min at RT. We then rinsed the samples three times with PBS and stored in PBS at 4°C until staining.

For fluorescence staining, we permeabilized and blocked cells for 1 h in RT using antibody dilution buffer (ADB) containing 1% bovine serum albumin (BSA; Sigma-Aldrich #A3294) and 0.1% Triton X-100 (Sigma-Aldrich #T8787) in PBS. Following blocking step, we applied Mouse Anti-Human CD144 staining (BD Pharmingen #555661, used at 1:100) for overnight at 4°C. After rinsing three times with PBS, we applied a solution containing ActinRed 555 (Thermo-Fisher Scientific #R37112, used at 1:1000) and Hoechst 34580 (Invitrogen #H21486; used at 1:1000) for 2 h incubation at 4°C. After rinsing three times with PBS, we applied a secondary staining solution containing Anti-mouse Alexa Fluor 647 Conjugate (Cell signaling #4410, used at 1:500) for overnight at 4°C, followed by rinsing three times with PBS.

In addition to the staining described above, we labeled focal adhesions by co-incubating cells with a Rabbit Anti-Paxillin staining (Abcam #ab32084, used at 1:100) together with the anti-VE-cad antibody, followed by an Anti-Rabbit Alexa Fluor 488 conjugate antibody (Cell signaling #4412, used at 1:500), applied together with the anti-mouse secondary antibody. Because we used the 488 nm channel for paxillin in this experiment, we coated micropatterns with non-fluorescent gelatin (Section 2.1.2). we prepared all staining solutions in ADB. We imaged cells on a Nikon ECLIPSE Ti2-E spinning disk microscope using 20× air and 60× oil immersion objectives.

### 2.3 Junction length measurements

We quantified junction length using ImageJ 1.54p software from fixed images of HUVEC pairs. We included only patterns occupied by exactly two cells, each with a single nucleus, and displaying a continuous VE-cad-positive junction. We traced the junction manually along its contour using the segmented line tool, from the point where it met the pattern edge on one side to the corresponding point on the opposite side. We measured the length in calibrated images (µm). In total, we analyzed 26 doublets per pattern from four independent experiments.

Data are presented as mean ± SD. Because doublets imaged within the same experiment are not independent, we performed statistical comparisons on experiment means. For each independent experiment (N = 4), we calculated the mean junction length for each pattern and compared the two patterns using a two-tailed paired t-test, with pairing by experiment. Data are displayed as SuperPlots [19], showing individual doublets together with experiment means. We performed statistical analysis in JMP 19 Student Edition and considered p < 0.05 statistically significant.

### 2.4 Live-cell imaging and data analysis

After overnight incubation, we performed live-cell imaging on a Nikon ECLIPSE Ti2-E spinning disk microscope. We conducted the first experiments using a 60× oil immersion objective, and the following experiments using a 40× oil immersion objective, to increase the number of patterns per field of view, and thus the number of cells available for analysis. We set the temperature of the microscope incubation chamber to 37.5°C and turned on several hours before imaging, to allow the temperature to stabilize and avoid focus drift. We set gas flow rates were to 0.8 L/min air and 0.04 L/min CO_2_ (corresponding to approximately 5% CO_2_).

We selected positions containing one or two cells per pattern and imaged the cells in brightfield (BF) mode at 15-min intervals for a total duration of 5-24 h, depending on the experiment. To analyze, for each video we selected the first five frames in which both nuclei were clearly visible and in focus, spaced 30 min apart, starting from the beginning of imaging or the formation of the doublet. We marked the centers of the two nuclei using the Manual Tracking tool in ImageJ 1.54p, yielding image coordinates (*x*_1_, *y*_1_) and (*x*_2_, *y*_2_) in pixels. We defined the components of the nucleus–nucleus vector as:

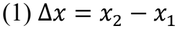

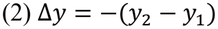

where the sign of Δ_*y*_ is inverted because the y-axis in ImageJ points downward, whereas the standard convention for angles assumes an upward-pointing y-axis.

We calculated the orientation of the nucleus–nucleus axis as:

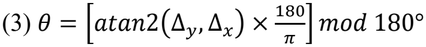

since the axis is undirected, θ is defined modulo 180°.

We aligned micropatterns with the image axes, so that θ = 0° corresponds to the long axis of the pattern, perpendicular to the narrow central region of the bowtie.

We calculated the change in axis orientation between consecutive frames as:

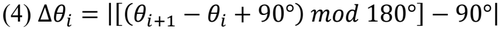

this expression accounts for the periodicity of θ, so that, for example, a change from 175° to 5° is counted as 10° rather than 170°. For each video, the mean of the four values of Δθ was calculated, yielding a single value representing the mean change in axis orientation per 30-min interval.

We generated rose diagrams in MATLAB (R2026b, MathWorks) using the polarhistogram function, with 15° bins and bar heights expressed as the percentage of all angles measured for each pattern. Since the axis is undirected, orientations were binned over 0-180° and mirrored over 180-360° for display. Because angles measured in the same pair are not independent, we tested the presence of a preferred orientation using a second-order analysis: for each pair, we calculated the mean vector of the doubled angles, and tested the mean of these vectors against zero using Hotelling’s one-sample test [20].

We classified each video visually as showing rotation when the two cells moved around each other by more than 90° during imaging, as determined by following the identity of each cell over time; for rotating pairs, we recorded the direction of rotation (clockwise or counterclockwise).

We performed statistical analysis in JMP 19 Student Edition, with each video considered as one sample. We compared the proportion of videos in which rotation was observed between pattern geometries using Fisher’s exact test and tested the presence of a directional bias in rotation using an exact binomial test, with an expected probability of 0.5 for each direction. We compared the mean change in axis orientation between pattern geometries using the Wilcoxon rank-sum test. All tests were two-sided, and p < 0.05 was considered statistically significant.

## 3 Results and discussion

We successfully engineered ECM micropatterns which can accommodate EC pairs to control cell-cell junction position. We tested several shapes and sizes, starting from the hollow-square and H-shaped patterns used by Tseng et al. to pattern pairs of epithelial cells [8]. These shapes were less suitable for obtaining HUVEC pairs with controlled junction positions (Supplementary Fig. S1). In contrast to epithelial cells, which spread over the entire envelope of the pattern including the ECM-free regions, HUVEC pairs on these patterns did not adopt the overall pattern geometry. Instead, the cells were concentrated along the adhesive frame, and their configuration varied considerably between patterns. We found the most suitable shapes for obtaining cell pairs with controlled junction positions to be a filled square and a bowtie, the latter adapted from the study of Liu et al. on ECs [9]. After testing micropattern sizes in a range of 40-65 µm (Supplementary Fig. S2 and Fig. S3), we chose to proceed with a size of 50 µm as it best accommodated pairs of ECs. The chosen geometries and the representative spatial arrangement of EC pairs, F-actin, VE-cad, and nuclei on the patterns are shown in Fig. 3.

**Fig. 3.**
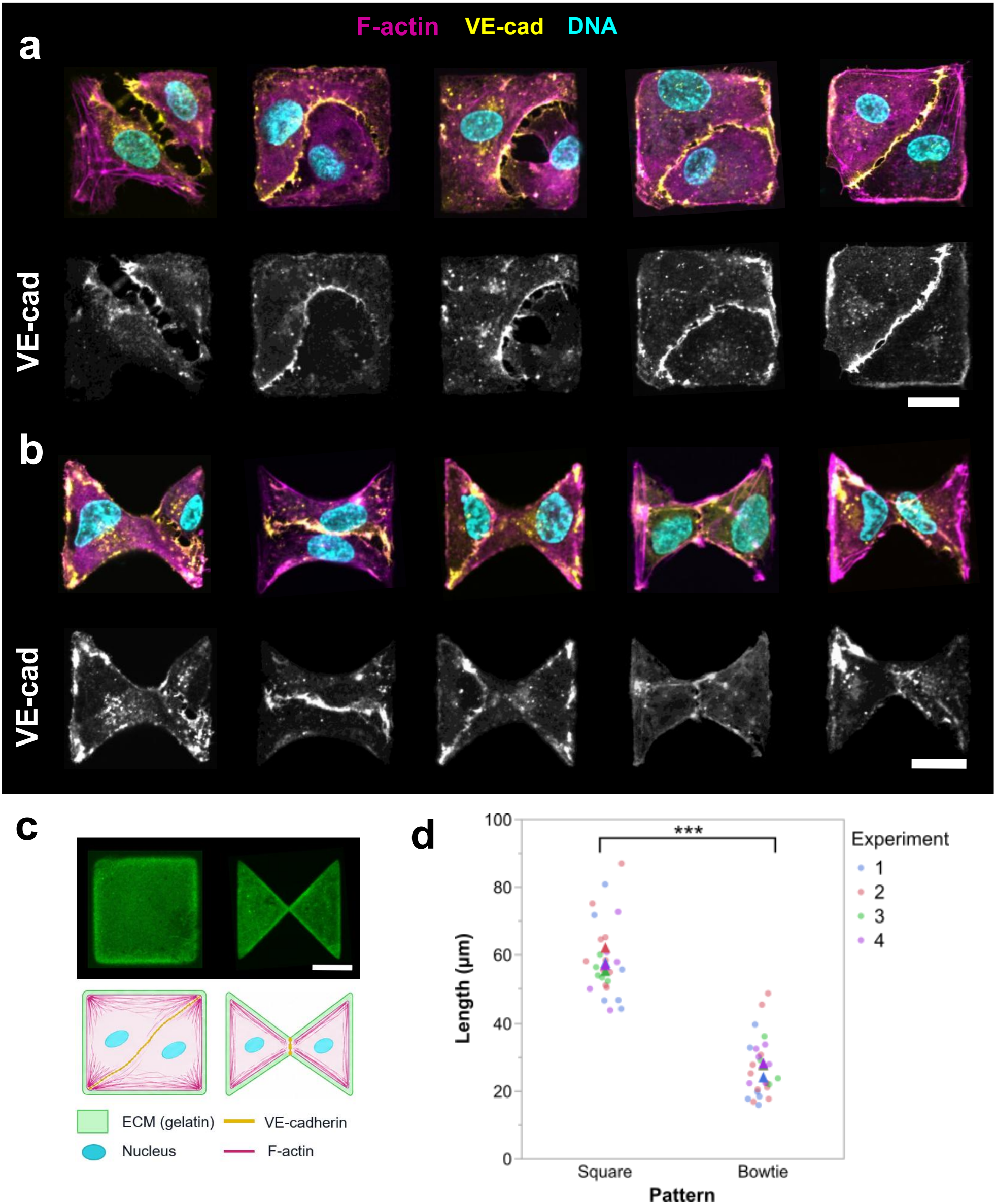
Micropattern geometry influences cell–cell junction position and length in HUVEC pairs. (a,b) Representative immunofluorescence images of fixed HUVECs on 50 µm square (a) and bowtie (b) micropatterns. Images were stained for F-actin (magenta), VE-cad (yellow) and DNA (cyan). All micrographs were taken on a confocal spinning disk microscope with a 60× oil immersion objective; Scale bar: 20 µm. (c) Oregon Green 488-gelatin micropatterns and schematic of characteristic cellular organization; Scale bar: 20µm. (d) Junction lengths measured on 50 µm square and bowtie micropatterns. Circles represent individual doublets (n = 26 per pattern), and triangles represent the means of independent experiments (N = 4); colors indicate experiment. Junctions on bowtie patterns were significantly shorter than on square patterns (26.9 ± 8.7 µm vs. 58.8 ± 11.1 µm, mean ± SD). ***p < 0.001, paired t-test on experiment means.

Gelatin micropatterns fabricated by maskless photopatterning reproducibly confined HUVEC pairs. On both geometries, the cells spread over the entire adhesive area, with their edges closely following the pattern boundaries. On bowtie patterns, each cell occupied one triangle, and the junction was consistently located at the narrow central region of the pattern, with its edges positioned above the non-adhesive regions on either side. On square patterns, in contrast, the junction crossed the pattern in variable orientations, and its path ranged from straight to curved. These observations are consistent with the principle described by Tseng et al. [8] for epithelial cell pairs, in which junctions were stabilized in configurations where their extremities lay above ECM-free regions, whereas no preferred junction position was observed when the ECM lined the entire periphery of the doublet.

Junction length was significantly shorter on bowtie than on square micropatterns (26.9 ± 8.7 µm vs. 58.8 ± 11.1 µm; mean difference between experiment means 31.2 µm, 95% CI 25.8–36.6 µm; n = 26 doublets per pattern, N = 4 experiments; paired t-test, p < 0.001). This difference was consistent across all independent experiments (Fig. 3d; Online Resource 1).

Since junction positioning has been shown to depend on the spatial organization of cell-matrix adhesion [8], we next examined the spatial relationship between cell–cell junctions and focal adhesions. Cells on both pattern geometries were stained for paxillin, a focal adhesion protein (Fig. 4). On both geometries, paxillin was concentrated at the cell periphery, coincident with the edges of F-actin stress fibers, whereas VE-cad was enriched mainly at the cell-cell junction, indicating that cell-cell and cell-matrix adhesions occupied largely distinct regions of the doublet. This segregation was particularly evident on bowtie patterns, where paxillin accumulated at the outer corners of each triangle, away from the narrow central region where the junction was located. In addition, the suspended edges of the cell pairs on the bowtie micropatterns were enriched with F-actin stress fibers, consistent with previous reports [21,22]. These observations were obtained in fixed cells; hence they reflect junction position at a single time point.

**Fig. 4.**
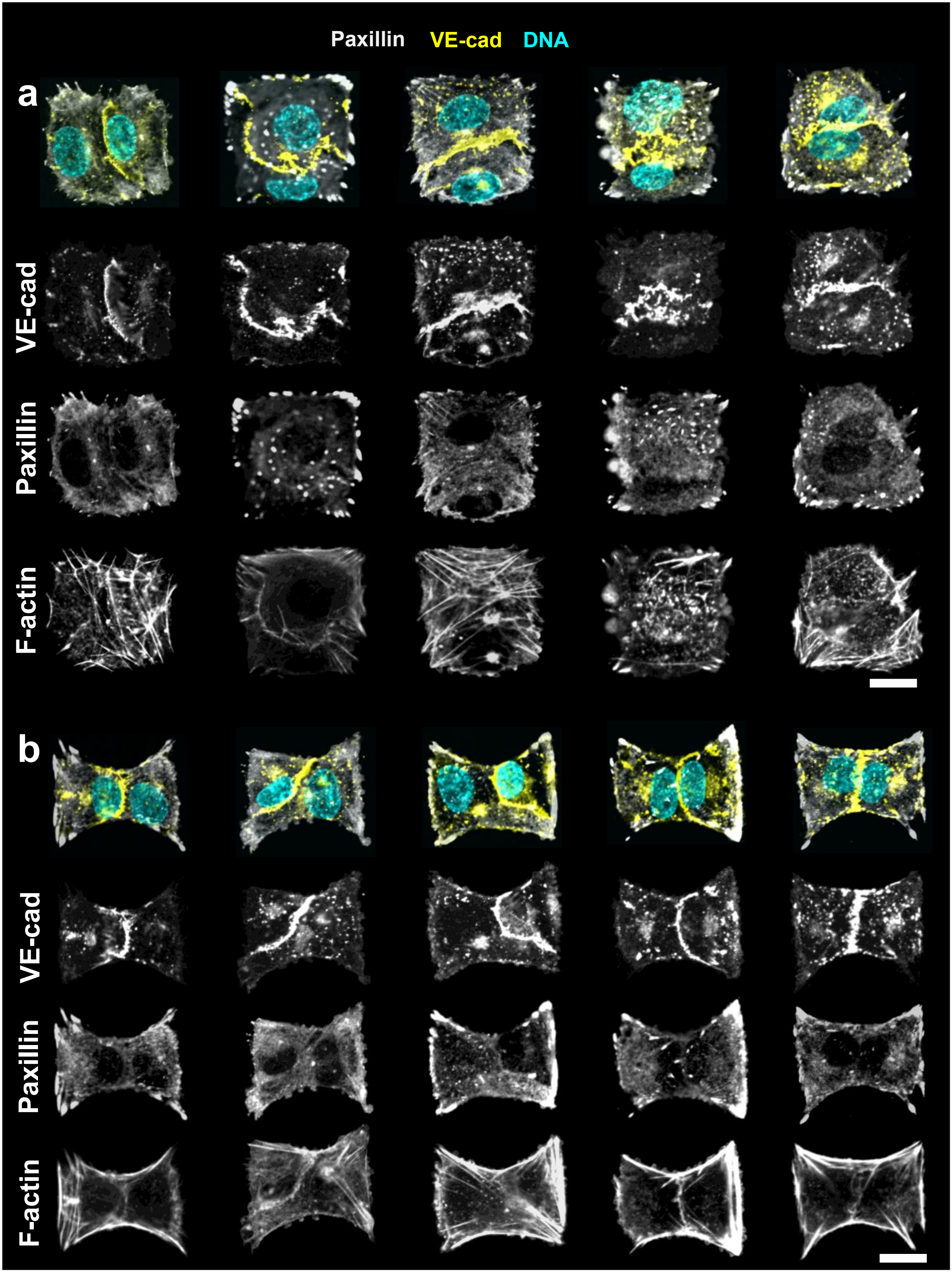
Spatial relationship between cell-cell junctions and focal adhesions. Representative immunofluorescence images of fixed HUVECs micropatterned with gelatin on 50 µm square (a) and bowtie (b) shapes. Composite images show VE-cad (yellow), paxillin (white) and DNA (cyan); single-channel images of VE-cad, paxillin and F-actin are shown in grayscale. All photos were taken on a confocal spinning disk microscope with a 60× oil immersion objective; Scale bar: 20 µm.

To examine junction dynamics, we observed HUVEC pairs by live-cell imaging. The two geometries produced markedly different behaviors. On square patterns, the cells frequently rotated around each other, so that the junction did not maintain a fixed position (Fig. 5a; Supplementary Movie 1), whereas on bowtie patterns the junction remained at the narrow central region throughout imaging (Fig. 5b; Supplementary Movie 2). Pairs that formed by division during imaging showed the same geometry-dependent behavior (Fig. 6). On square patterns, the daughter cells rotated around each other following division (Fig. 6a; Supplementary Movie 3). On bowtie patterns, the dividing cell rounded up, after which each daughter cell spread into one of the triangles and the junction formed at the narrow central region, as in pairs present from the start of imaging (Fig. 6b; Supplementary Movie 4).

**Fig. 5.**
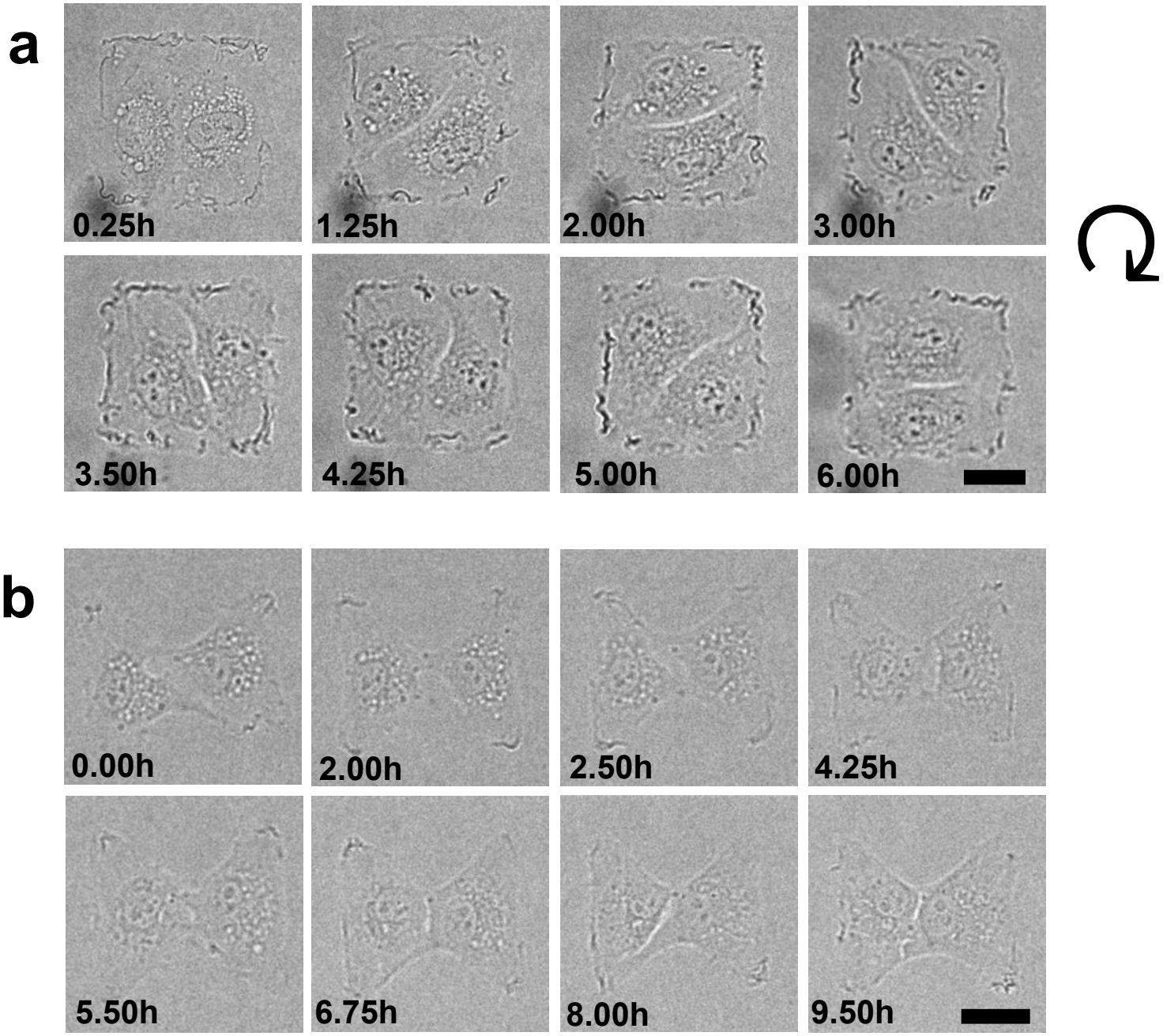
Live-cell imaging of a HUVEC pair on 50 µm square (a) and bowtie (b) patterns. Representative BF frames from a video in which the doublet was present from the beginning of imaging, acquired with a 60× oil immersion objective. (a) The cells rotate around each other clockwise. (b) The position of the cell–cell junction remains stable; scale bar: 20 µm.

**Fig. 6.**
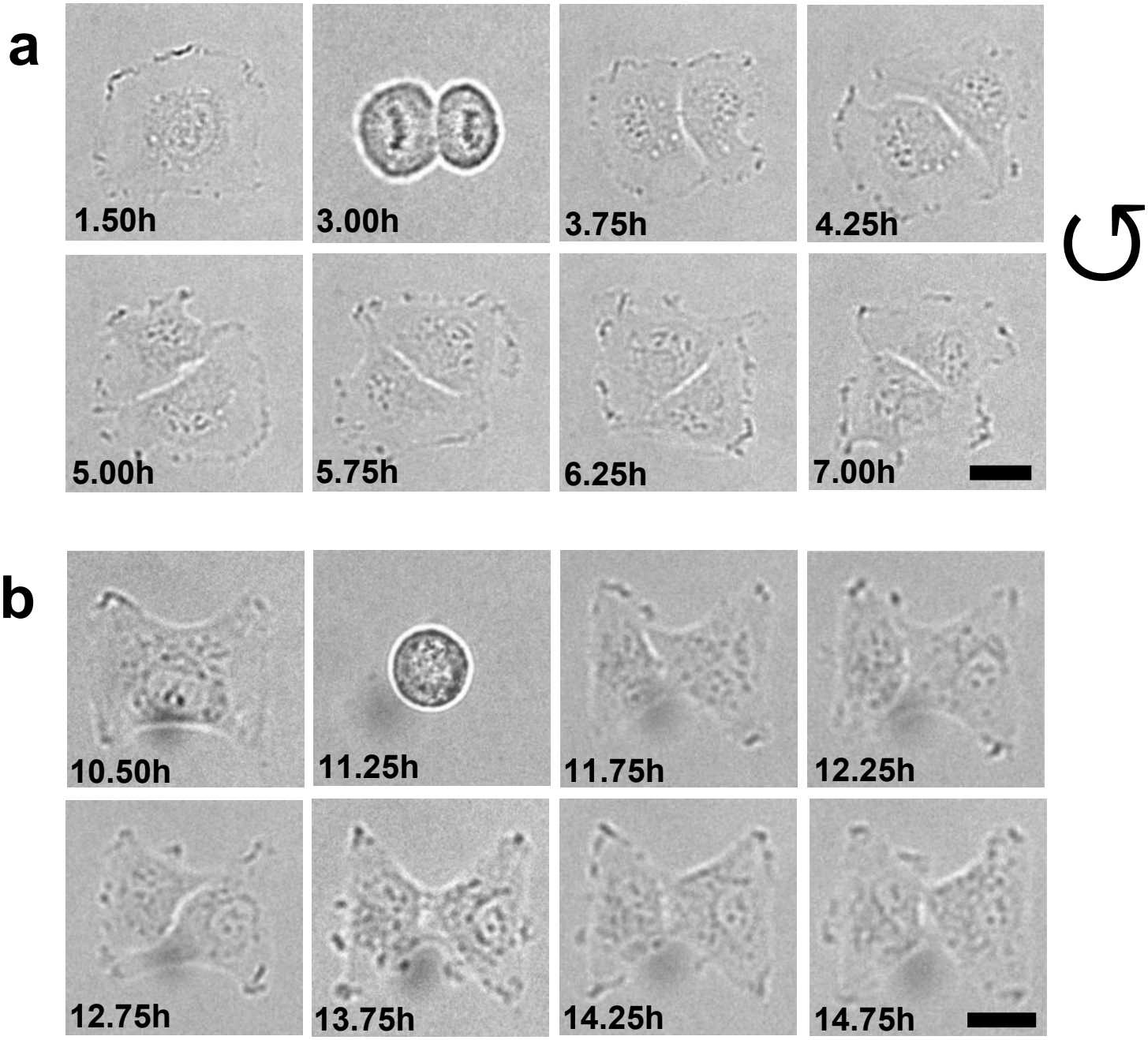
Live-cell imaging of a dividing HUVEC on 50 µm square (a) and bowtie (b) patterns. Representative BF frames from a video that began with a single cell, acquired with a 60× oil immersion objective. (a) The cell divided at the beginning of imaging and the daughter cells rotate around each other counterclockwise. (b) The cell divided after ∼11 h, each daughter cell occupies one triangle, and the position of the cell–cell junction remains stable; scale bar: 20 µm.

We quantified these differences by measuring the orientation of the nucleus-nucleus axis (Fig. 7a,b, Online Resource 1). On bowtie patterns, the orientations of the axis were significantly concentrated around the horizontal axis (p < 0.0001, second-order Hotelling’s test; Fig. 7b), consistent with one cell occupying each triangle. On the other hand, on square patterns no preferred orientation was detected (p = 0.51; Fig. 7a).

**Fig. 7.**
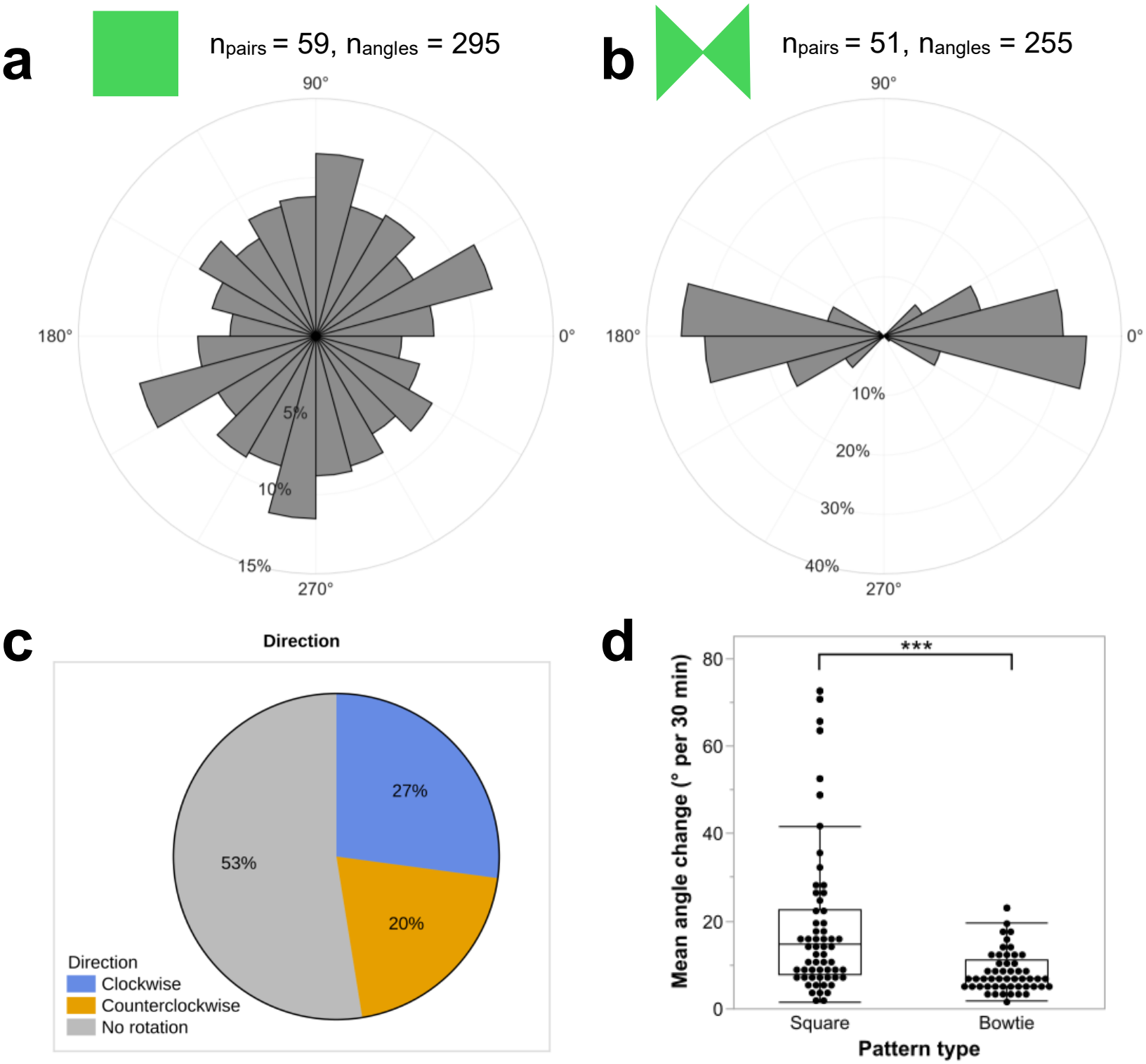
Orientation and rotation of HUVEC pairs on square and bowtie micropatterns. Rose diagrams of the orientation of the nucleus-nucleus axis on (a) square (left; 59 pairs, 295 angles) and (b) bowtie (right; 51 pairs, 255 angles) patterns. Bar heights indicate the percentage of all angles measured for each pattern. Note the different radial scales. Orientations on bowtie patterns were concentrated around 0° (p < 0.0001), whereas no preferred orientation was detected on square patterns (p = 0.51; second-order Hotelling’s test). (c) Proportion of pairs on square patterns that rotated clockwise or counterclockwise or did not rotate during imaging (n = 59); no rotation was observed on bowtie patterns (0 of 51). (d) Mean absolute change in axis orientation per 30 min for each pair on square and bowtie patterns; each dot represents one video. Boxes show the median and interquartile range; whiskers extend to the most extreme values within 1.5 × the interquartile range (***p < 0.001, Wilcoxon rank-sum test).

Rotation was observed in 28 of 59 pairs on square patterns (47%) and in none of the 51 pairs on bowtie patterns (p < 0.0001, Fisher’s exact test; Fig. 7c, Online Resource 1). Because the probability of observing rotation increased with imaging duration (Supplementary Fig. S4), this proportion likely underestimates its frequency; among square-pattern pairs imaged for more than 5 h, 21 of 34 (62%) rotated. Rotation occurred in both directions (16 clockwise and 12 counterclockwise) without a significant directional bias (p = 0.57, binomial test), and its direction was not related to whether the pair was present from the start of imaging or formed by division (p = 1.0, Fisher’s exact test). In contrast, none of the 28 bowtie-pattern pairs imaged for more than 5 h rotated (Online Resource 1). To quantify the motion of the pairs independently of the visual classification, the mean absolute change in axis orientation per 30-min interval was calculated for each pair. This change was larger on square than on bowtie patterns (18.8° vs. 8.4° per 30 min; p < 0.0001, Wilcoxon rank-sum test; Fig. 7d, Online Resource 1), with the residual value on bowtie patterns likely reflecting small fluctuations in nuclear position and measurement error.

These dynamics are consistent with the observations of Tseng et al. [8] for epithelial doublets, which rotated persistently on hollow square patterns, where ECM along the entire periphery provides a continuous track for cell movement, but adopted stable configurations on patterns containing ECM-free regions, with the junction positioned above these regions. The bowtie geometry provides such regions on both sides of its narrow center, where the junction was consistently located. Tseng et al. further showed that the final orientation of daughter cells is not dictated by the division axis but results from active repositioning in response to pattern geometry [8], in agreement with the configuration adopted by HUVECs after division on bowtie patterns (Fig. 6b). Persistent rotation of confined pairs has also been reported specifically for ECs: capillary ECs on square fibronectin islands displayed spontaneous, coordinated rotation, attributed to their high migratory persistence and mechanical coupling between neighboring cells [10], and a computational study noted that EC pairs, unlike fibroblast pairs, rotate persistently on adhesive micropatterns [23]. Because such rotation arises from spontaneous symmetry breaking rather than from an external directional cue, its direction is not predetermined, consistent with the comparable numbers of clockwise and counterclockwise rotations observed here. Together, these results show that bowtie micropatterns stabilize the position of the intercellular junction in HUVEC pairs, whereas the continuous adhesive periphery of square micropatterns allow for rotation.

## Supporting information

Online Resource 1

## Acknowledgements

This work was inspired by the pioneering micropatterning studies of Manuel Théry and colleagues. This research was supported in part by the Israel Science Foundation (ISF) under Personal Research Grant No. 1925/23.

