## Supplementary information for "Extracellular Matrix Micropatterning for Regulation of Endothelial Cell-Cell Junction Position"

**(a)**

| Magnification \ Size | 50 µm | 60 µm | 70 µm | 80 µm |
| --- | --- | --- | --- | --- |
| 20× | 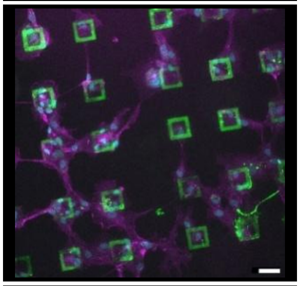 | 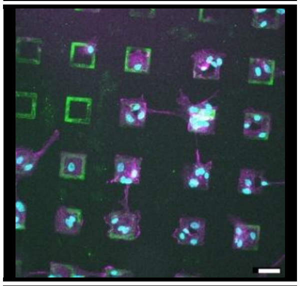 | 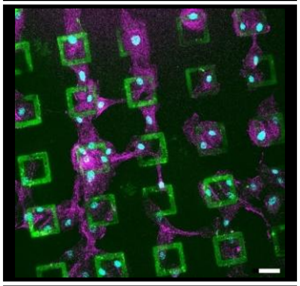 | 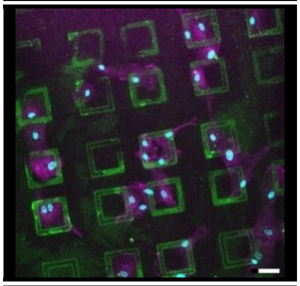 |
| 60× | 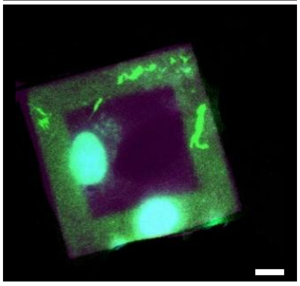 | 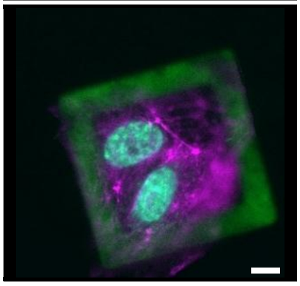 | 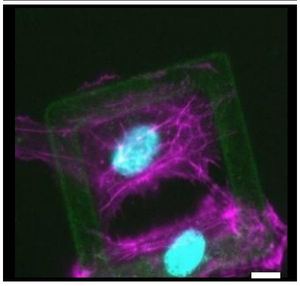 | 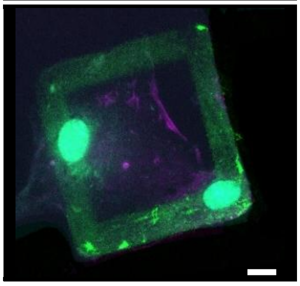 |

**(b)**

| Magnification \ Size | 50 µm | 60 µm | 70 µm | 80 µm |
| --- | --- | --- | --- | --- |
| 20× | 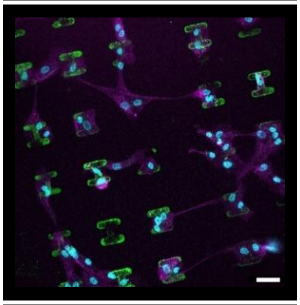 | 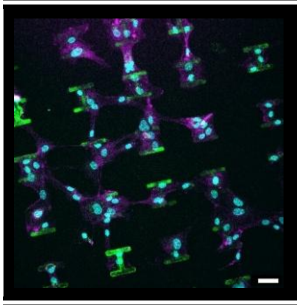 | 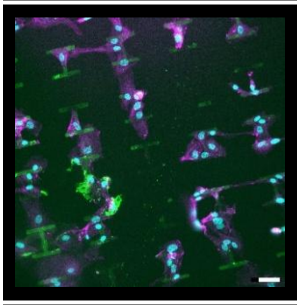 | 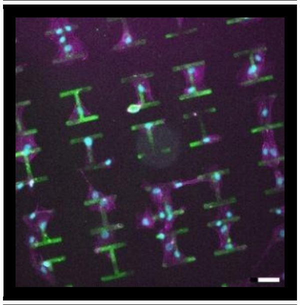 |
| 60× | 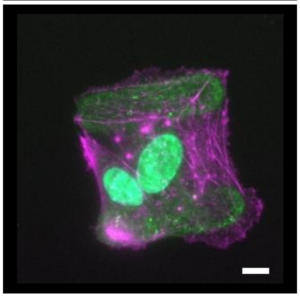 | 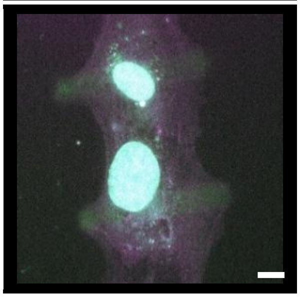 | 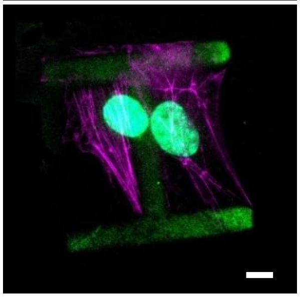 | 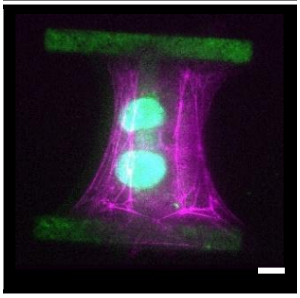 |

**Fig. S1** HUVECs on (a) hollow square and (b) H-shaped micropatterns of different sizes. Immunofluorescence photos after fixation and staining of HUVECs seeded on micropatterns with side lengths of 50, 60, 70 and 80 µm. 1st row: 20× magnification, showing pattern occupancy; scale bars: 50 µm. 2nd row: representative cell doublets at 60× magnification; scale bars: 10 µm. Gelatin patterns are shown in green, F-actin in magenta and nuclei in cyan.

For all pattern sizes, the line width was kept constant at 8 µm, so that only the overall dimensions of the patterns were varied. Patterns were arranged with a spacing of 75 µm. This spacing was insufficient, as cells frequently extended protrusions and formed connections between neighboring patterns. The 70 and 80 µm patterns proved too large for HUVEC doublets, as the cells did not extend over the entire pattern. This was particularly evident on the H-shaped patterns, where the cell pair occupied mainly the central region and did not reach the ends of the horizontal bars, indicating that patterns of 50-60 µm were the most suitable.

In contrast to epithelial cells, which spread over the entire envelope of the pattern including the ECM-free regions, HUVEC doublets on these patterns did not adopt the overall pattern geometry. Instead, the cells were concentrated mainly in the center of the pattern along the adhesive lines, and their configuration varied considerably between patterns.

**(a)**

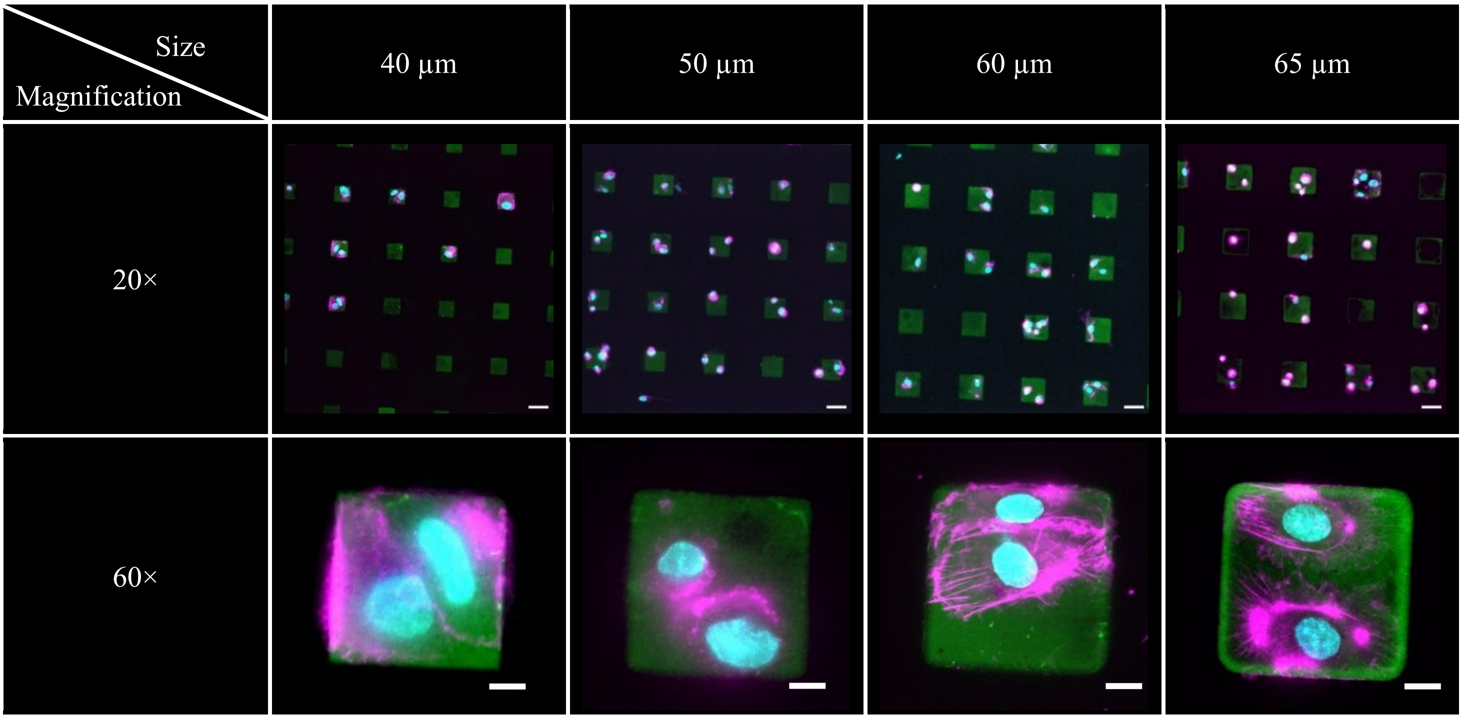

**(b)**

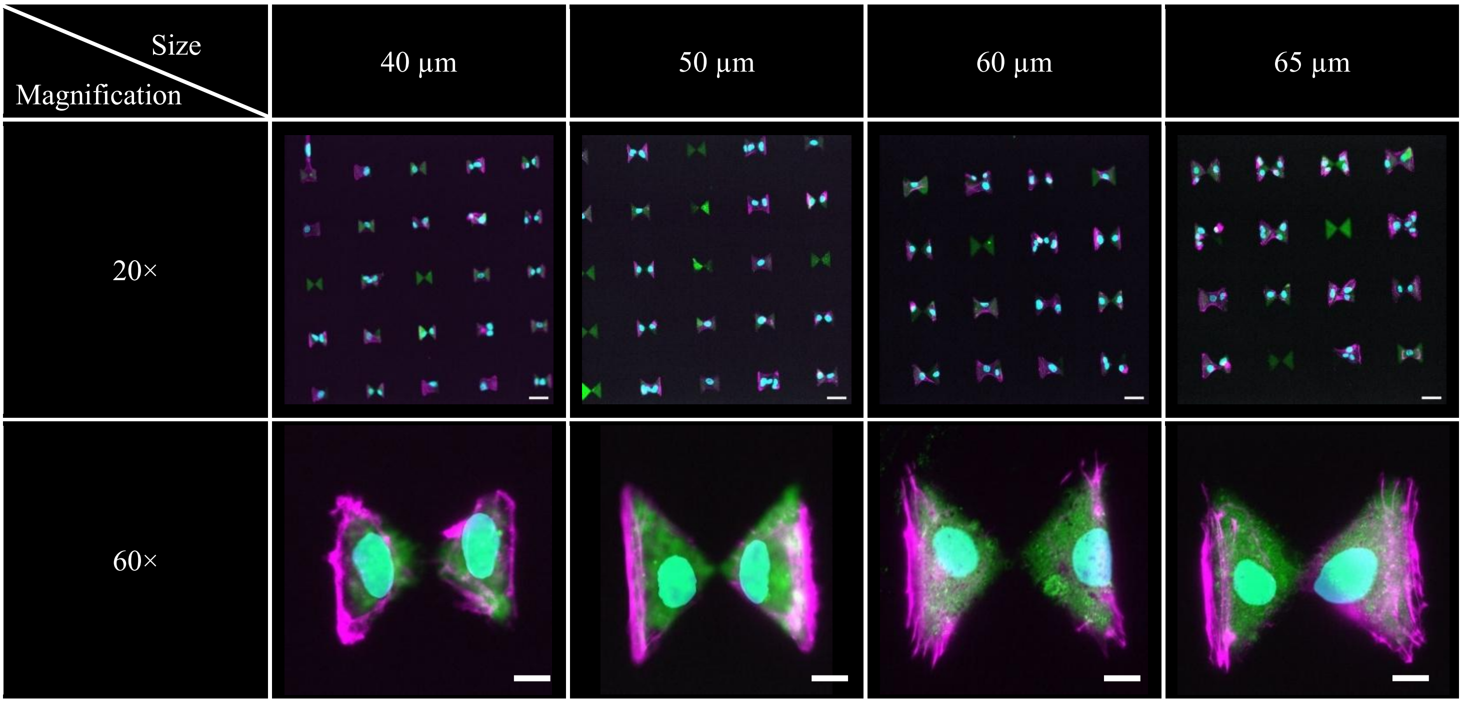


**Fig. S2** HUVECs on (a) square and (b) bowtie micropatterns of different sizes. Immunofluorescence photos after fixation and staining of HUVECs seeded on micropatterns with side lengths of 40, 50, 60 and 65 µm. 1st row: 20× magnification, showing pattern occupancy; scale bars: 50 µm. 2nd row: representative cell doublets at 60× magnification; scale bars: 10 µm. Gelatin patterns are shown in green, F-actin in magenta and nuclei in cyan.

As mentioned above, the 75 µm spacing was insufficient, therefore the spacing between patterns was increased to 100 µm. At 40 µm, the patterns were too small for HUVEC doublets: the cells appeared crowded, with the nuclei occupying a large portion of the pattern area and the cells frequently extending beyond the pattern edges. At 65 µm, the patterns were too large: the cells did not spread over the entire pattern, leaving regions of the pattern uncovered, particularly on the squares. In contrast, at 50 and 60 µm, HUVEC doublets spread over the patterns, and on the bowtie patterns, each cell consistently occupied one of the two triangles. Patterns of 50 and 60 µm were therefore selected for the subsequent experiments and compared.

In addition, many cells on the square patterns appeared rounded and poorly spread at all pattern sizes. Since this was not observed on the bowtie patterns within the same experiment, it was most likely related to the condition of the cells rather than to the pattern geometry. In subsequent experiments, a new batch of cells was used, and HUVEC doublets on square patterns spread over the entire pattern.

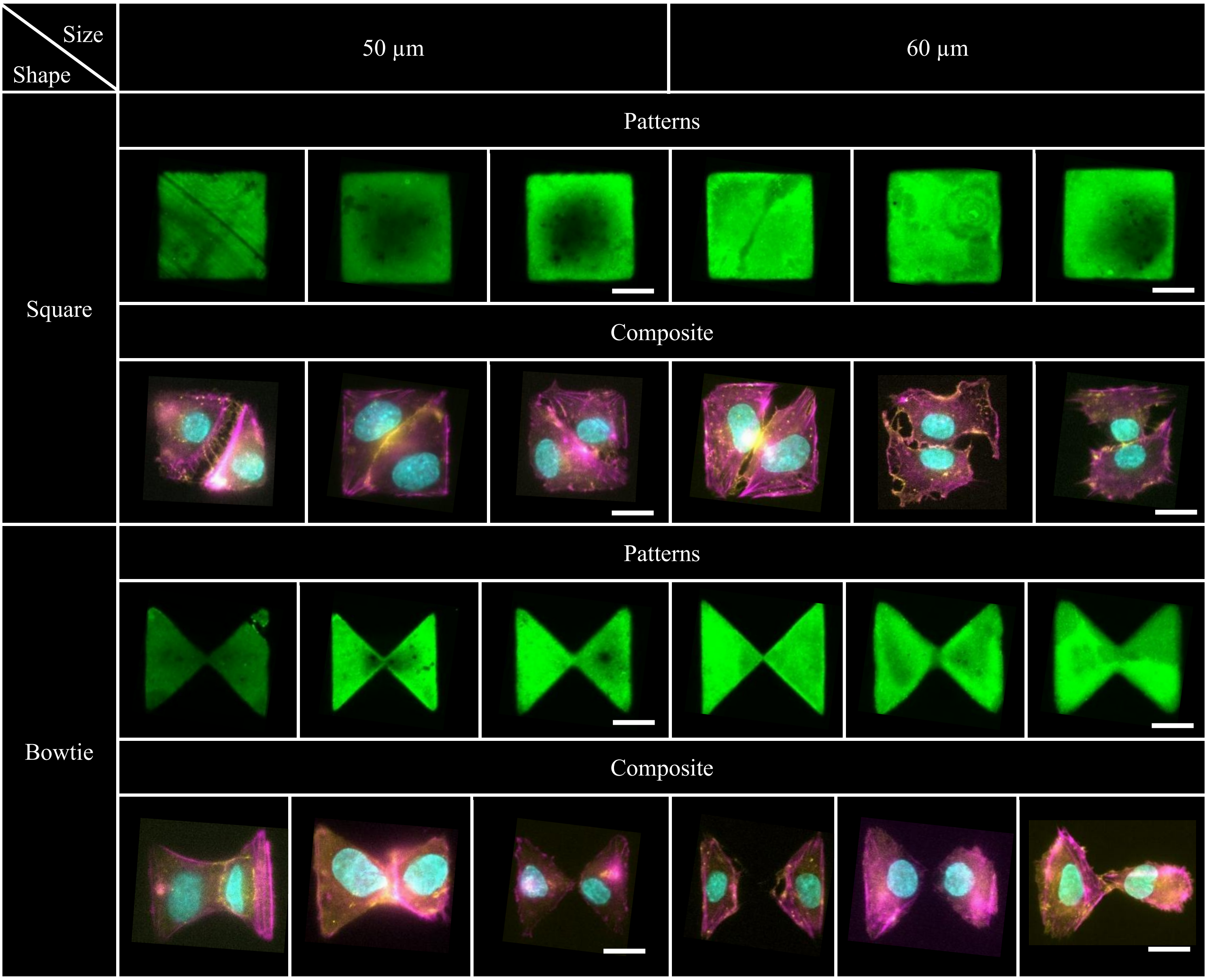


**Fig. S3** Comparison of HUVECs on square and bowtie micropatterns between two sizes. Representative immunofluorescence photos of gelatin micropatterns (Patterns) and HUVEC doublets on the corresponding patterns (Composite) for square (top) and bowtie (bottom) geometries with side lengths of 50 and 60 µm. The photos were taken at 60× magnification; scale bars: 20 µm. Gelatin patterns are shown in green, F-actin in magenta, VE-cadherin in yellow and nuclei in cyan.

The spacing between patterns was increased from 100 to 150 µm, to further reduce the likelihood of cells extending between neighboring patterns. The only consequence of this change was a reduction in the number of patterns per well, which did not affect the subsequent experiments. A spacing of 150 µm was used in all following experiments.

On 50 µm patterns, doublets consistently spread over the entire pattern, and the cell edges closely followed the pattern boundaries. On squares, the intercellular junction appeared as a well-defined line crossing the pattern, and on bowtie patterns, each cell occupied one of the two triangles, with the junction positioned at the narrow central region.

On 60 µm patterns, the overall configuration was similar, but the doublets showed greater variability: the cells did not always cover the entire pattern, their outlines were less regular, and in some cases the cells extended beyond the pattern boundaries. A size of 50 µm was therefore selected for both pattern geometries in all subsequent experiments. Using the same size for both geometries also allowed a direct comparison between them, independent of pattern size.

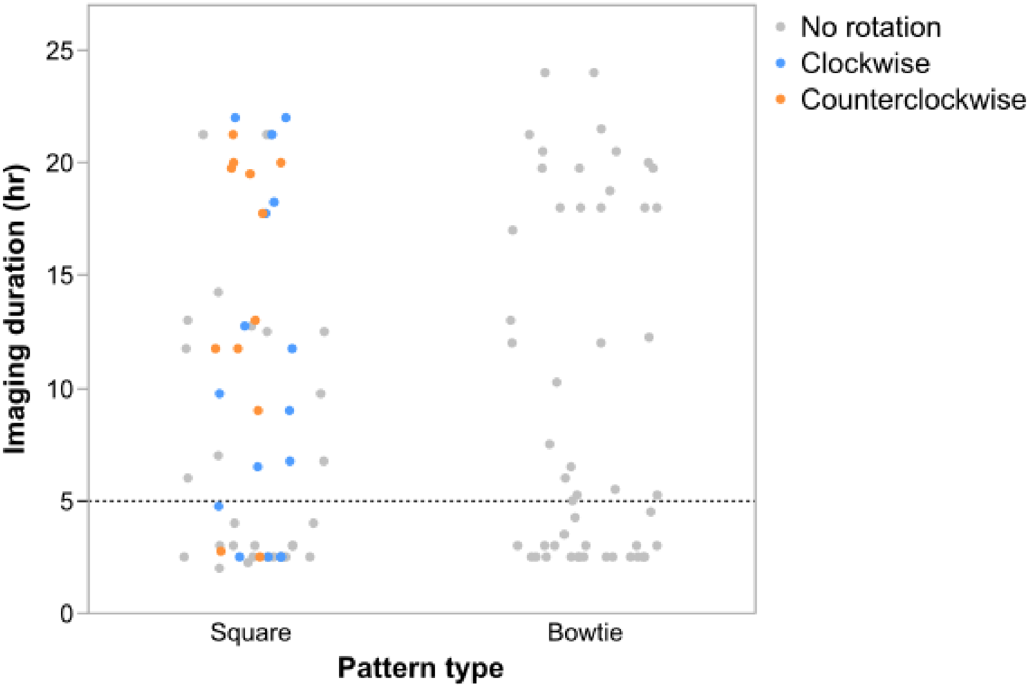


**Fig. S4** Imaging duration and rotation of HUVEC pairs on square and bowtie micropatterns. Each dot represents one video (square, n = 59; bowtie, n = 51), plotted according to its imaging duration and colored by rotation outcome: clockwise, counterclockwise or no rotation. Dots are horizontally jittered for visibility. The dashed line marks 5 h; among pairs imaged for more than 5 h, 21 of 34 rotated on square patterns, whereas none of 28 rotated on bowtie patterns.
